# A phenotypic screen of adipocytic differentiation modulators to enhance hematopoietic recovery

**DOI:** 10.64898/2026.12.04.768540

**Authors:** Vasco Campos, Frédérica Schyrr, Alejandro Alonso-Calleja, Aurélien Oggier, Rita Sarkis, Tatiana Smirnova, Silvia F Lopes, Benoit von der Weid, Damiano Banfi, Fabien Kuttler, Gerardo Turcatti, Olaia Naveiras

## Abstract

Bone marrow (BM) preadipocytes and adipocytes are part of the same differentiation axis and co-exist within this organ with hematopoietic cells. Mature adipocytes have been associated to reduced hematopoietic progenitor proliferation whereas pre-adipocytes can efficiently support their growth, suggesting that modulating the adipocytic differentiation axis could steer hematopoietic function. We used digital holographic microscopy to perform a label-free, high-throughput *in vitro* phenotypic screen of 4,543 compounds to identify modulators of adipocytic differentiation. Candidate compounds were screened further for hematopoietic toxicity and niche-mediated effects on hematopoietic proliferation. The *in vitro* screen identified calcipotriol, a vitamin D analogue. In mice, treatment with calcipotriol remodeled adipocytes in a dose-dependent manner and increased hematopoietic progenitors undergoing lethal irradiation followed by BM transplantation. Our approach provides a useful tool to study adipocyte biology, demonstrates the feasibility of modulating the adipocytic differentiation axis in the BM and indicates its potential in clinically relevant conditions of high hematopoietic demand.

**Graphical abstract:** 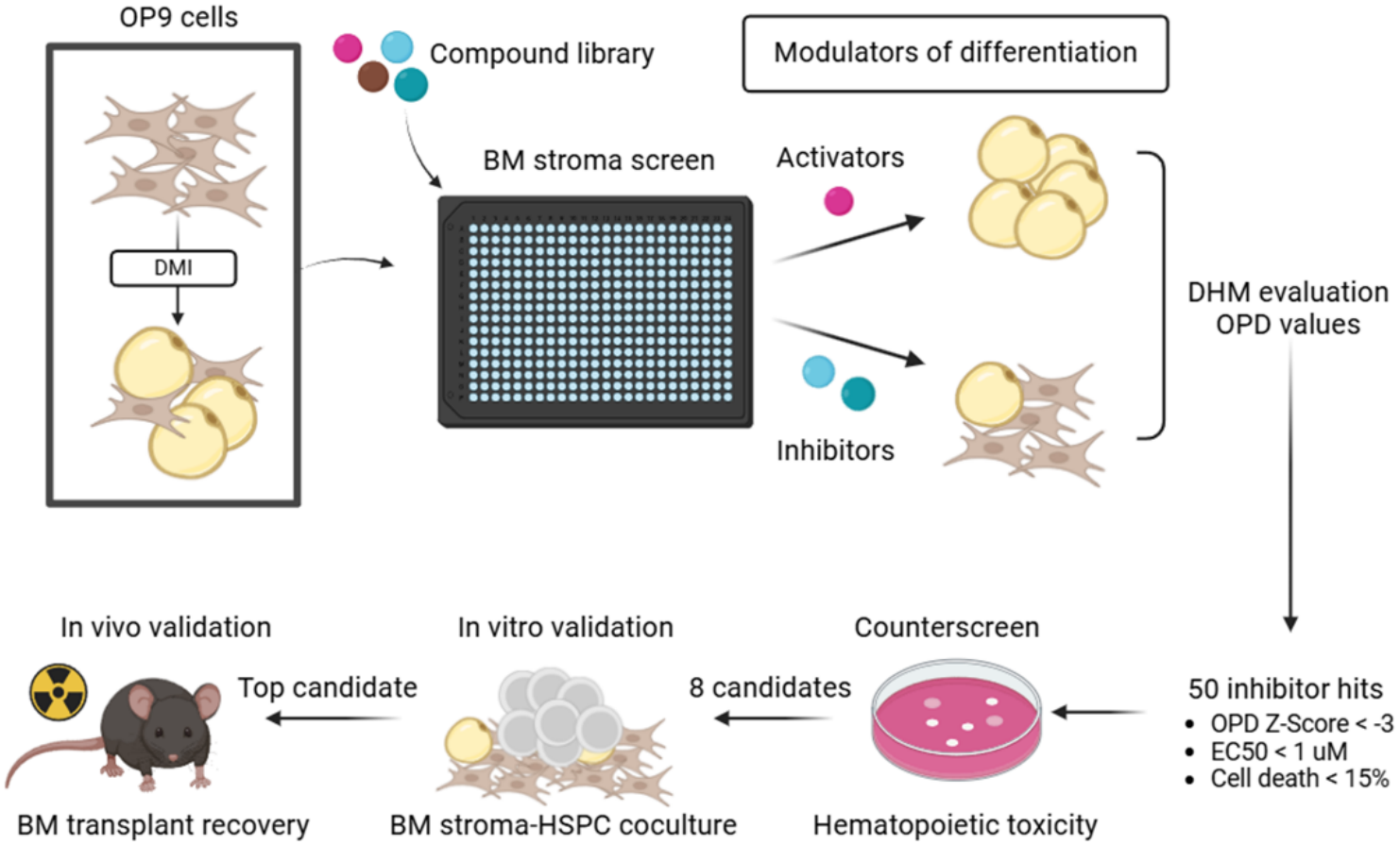

## Introduction

Adult Hematopoietic Stem and Progenitor Cells (HSPCs) reside in the bone marrow (BM) niche, a structure that regulates the balance of cellular quiescence, self-renewal and commitment towards progenitor cells in a demand-adapted manner (1). This tightly orchestrated balance is controlled by a combined input of different soluble factors, such as cytokines, and non-soluble cues that require cell-cell contact (2). This highly plastic niche is formed by several cellular players, mainly endothelial cells, osteoblasts, adipocytes, and a variety of transcriptionally defined stromal progenitor cells (3). BM Stromal Cells (BMSCs), formerly denominated mesenchymal stromal cells (4), constitute a heterogenous population that has been shown to express high levels of C-X-C motif chemokine 12 (CXCL12), Ang-1, IGF-1, and stem cell factor (SCF), all key molecules for the homing and maintenance of HSPCs (5, 6). Furthermore, BMSCs contain progenitors capable of differentiation into both osteoblasts and marrow adipocytes, both of them having a role in hematopoietic support (7).

BM adipocytes were classically thought of as passive “space-filler” in the bone cavity. Challenging this classic view, evidence accumulated over the past decade has shown their role in forming a distinct endocrine organ, capable of secreting hormones such as adiponectin and leptin, therefore contributing to the overall metabolic regulation of the organism (8, 9). In a broader sense, BM adipose (BMA) tissue is now recognized as a structure with a distinct origin and function, drawing increasing attention from a variety of research fields, such as metabolism, cancer, bone physiology and hematopoiesis (9, 10).

The amount of BMA tissue is inversely correlated with hematopoietic activity in mice (11) and humans (12), a phenomenon that is routinely used in the clinic as a diagnostic criterion for hematopoietic failure (13). As opposed to red marrow, which contains abundant hematopoietic cells, Naveiras et al. (14) observed a decrease in both number and function of short-term HSPCs (ST-HSPCs) and multipotent progenitors in adipocyte-rich BM. Conversely, long-term HSPCs (LT-HSPCs) were preserved and retained their quiescence in adipocyte-rich BM regions. In addition, genetic ablation of adipocytes in A-ZIP mice, a model with partial depletion of adipocytes, was found to accelerate hematopoietic recovery after HSPC transplantation. Importantly, pharmacological blockage of adipogenesis using Bisphenol-A-DiGlycidyl-Ether (BADGE) or GW9662, both inhibitors of master regulator of adipogenesis peroxisomal proliferator-activated receptor gamma (PPARγ), partially recapitulated the effects of the genetic model (14).

We thus hypothesized that a microenvironment with less developed lipidation of the stromal components, should enhance hematopoietic recovery after BM transplantation. With the aim of discovering compounds capable of modulating the differentiation of the BM adipocyte lineage, we performed a label-free, high-throughput phenotypic screening approach based on digital holographic microscopy (DHM). This technique allowed us to evaluate adipocytic differentiation of cells *in vitro*, with cell lipidation as a measure of adipocytic maturation (15). Using OP9 cells as a surrogate for adipocytic lineage-primed BMSC (16, 17), we applied our screening pipeline to identify modulators of adipocytic differentiation. This approach identified calcipotriol, a vitamin D analogue (18), as the top candidate for *in vitro* inhibition of adipocytic differentiation. In agreement with these experiments, *in vivo* studies showed modification of BM adipocyte morphology and increased support of short-term hematopoietic progenitors. Our work underscores the plasticity of BM adipocytes and their role in hematopoietic physiology, showcasing the therapeutic potential of the modulation of the BM niche in the context of recovery from myelosuppressive insult.

## Results

### Digital holographic microscopy (DHM) identified modulators of adipocytic differentiation in OP9 cells

To identify novel pharmacological modulators of adipocytic differentiation, we screened 4’543 compounds. All compounds were dissolved in DMSO and tested in duplicates at 10 µM for a first screen. For our screen, we chose OP9 cells as a validated model system for both murine BMSCs and *in vitro*-derived BMAds (19, 20).

To induce adipocytic differentiation, we exposed confluent OP9 cells to a differentiation cocktail containing Dexamethasone, isobutylMethylxanthine and Insulin (DMI) together with each candidate compound for 6 days. We then imaged the cells by digital holographic microscopy (DHM) to avoid detachment artefacts (15). DHM allows label- and manipulation-free imaging of adipocytes based on optical path difference (OPD), with higher values indicating more advanced degrees of lipidation and cells appearing brighter in the images (Fig. 1A)(15). The Z-score for OPD was calculated based on the number of standard deviations to the average OPD value of the DMI-treated wells, and compounds were considered candidates for adipocyte differentiation inhibitors if the OPD values had Z-scores of -3 or lower. Analogously, compounds with an associated OPD value with a Z-score of +3 or higher were considered enhancers of adipocytic differentiation. The PPARγ inhibitor T0070907 (21) used at 10 µM was found to associate OPD values like those of OP9 cells not exposed to DMI, and was retained as a positive control for adipocytic differentiation inhibition (Fig. 1B). Compounds were considered hits if both technical replicates complied with the outlined criteria. A total of 180 inhibitor and 87 activator hits were thus identified for adipocytic differentiation.

**Figure 1.**
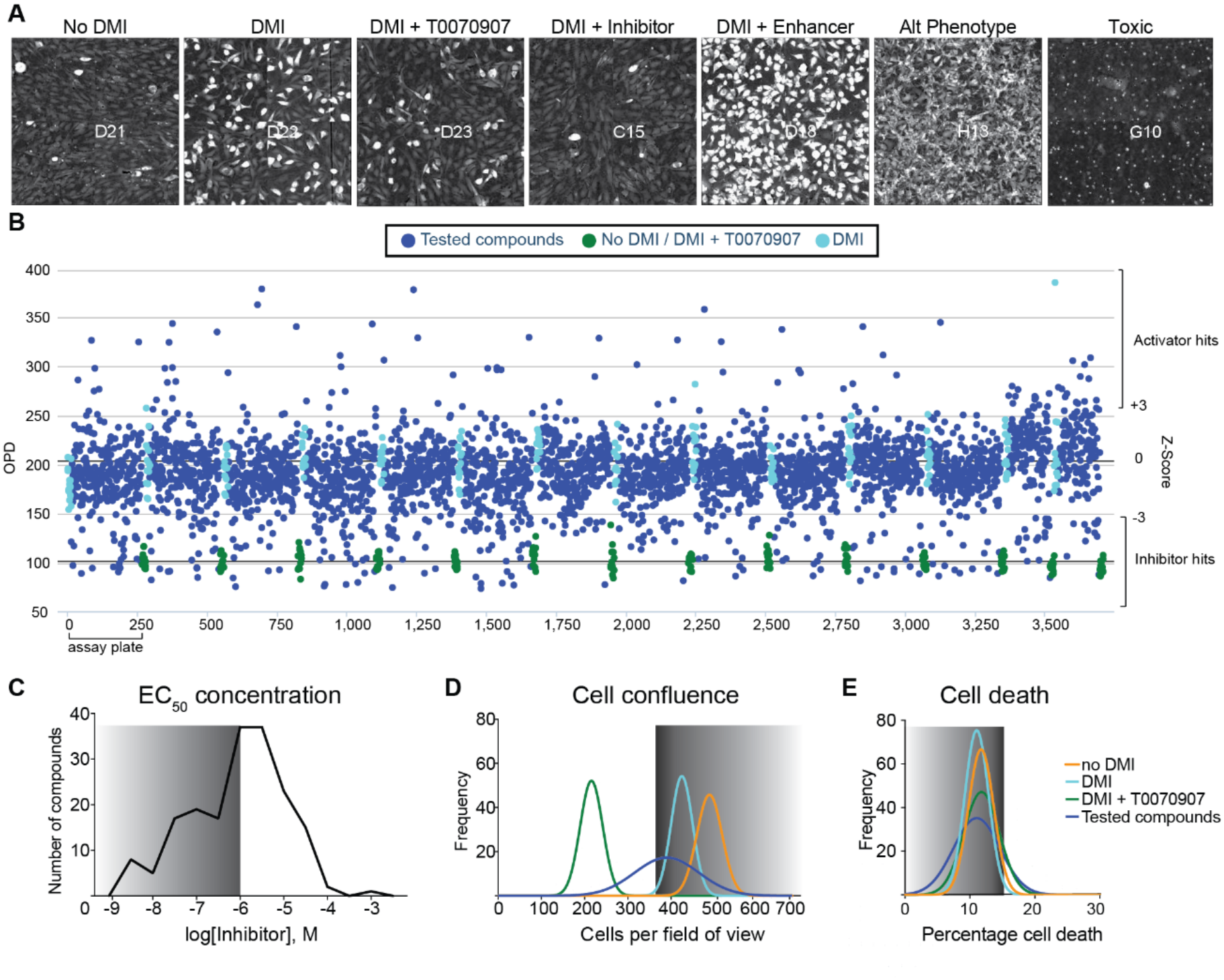
**A.** Representative DHM images of OP9 cells in control wells (4 images per well) and in wells plated with compounds exhibiting enhancement, inhibition of differentiation, or alternative phenotypes. **B**. Representation of the OPD values for all compounds tested, including the controls (two independent experiments, combined). **C.** Histogram of the EC_50_ concentrations at which each compound tested exhibited inhibition of adipocyte differentiation. Only compounds with an EC_50_<1 µM were selected for further counter-screens (grey area). **D**. Frequency distribution of compounds exhibiting differences in OP9 cell confluence and dead cells. Only compounds exhibiting OP9 cell numbers within three times the standard deviation of the control wells (DMI) were selected for further counter-screens (grey area). **E**. Frequency distribution of compounds exhibiting differences in OP9 cell death. Only compounds exhibiting OP9 cell death within the average plus three times the standard deviation of the control wells (DMI) were selected for further counter-screens (grey area). EC_50,_ concentration of a compound where 50% of the population exhibit a response; DMI, dexamethasone + indomethacine + insulin adipocytic differentiation cocktail.

In order to quantify the potency of the inhibition for *in vitro* adipocyte differentiation, the 180 inhibitors were subsequently tested for a dose-response in eight different concentrations with a half-log dilution, starting from 10 μM. The curves were fitted to a plateau at 0% response for baseline differentiation (DMI only), while 100% response was assigned to the positive control for adipocytic differentiation inhibition (T0070907 at 10 µM) (Fig 1D). With these parameters, all compounds exhibiting an EC_50_ above 1 µM were considered low potency and thus filtered out (Fig 1C). This step left us with 85 inhibitors of adipocytic differentiation.

We next aimed to determine the effect on cell number of the compounds that were considered hits based on OPD values and EC_50_. For this, we developed a custom Cell Profiler machine-learning-based classification pipeline to count individual cells from the DHM images of OP9 cells treated with the selected compounds. For any given compound, the analysis was conducted on the images obtained from OP9 cells treated with the dose closest to its calculated EC_50_. The Z-score for cell number was obtained based on the delta from the average cell number for DMI-treated wells. Compounds were considered to have a negative effect on cell confluence, and therefore filtered out, if the cell number value had a Z-score of -3 or lower (Fig. 1D).

As a final step to select the molecules with less *in vitro* toxicity, we determined the number of dead cells associated with each of the retained hits. The Z-score for cell death was calculated based on the average number of dead cells in the DMI-treated wells, and compounds were considered toxic, and therefore filtered out, if dead cell numbers had a Z-score of +3 or higher (Fig. 1E).

This strategy allowed us to narrow down the initial set of compounds to a selection of inhibitors that were potent (EC_50_ < 1 µM), did not reduce cell numbers and did not cause excessive stromal cell death. The hits were distributed across diverse chemical families, with flavonoids accounting for eight of the compounds that passed the selection filters (Supplemental Fig. 1). Further analysis showed that flavonoid-treated OP9 cells developed a distinct, alternative phenotype that was readily identified by the DHM screening approach as an increase in OPD which was independent of lipidation (Figure 1A right panel); they were thus considered false positives and filtered out. Collectively, the final screening pipeline yielded 50 compounds for further characterization.

### Effects of compound hits on hematopoietic cell proliferation

Once we had determined the effect of the selected compounds in our *in vitro* model of the BM stroma, we characterized their effect on hematopoietic cells. We developed an *in vitro* assay to discard compounds that could be toxic to the hematopoietic compartment or impede hematopoietic proliferation. Hematopoietic stem and progenitor cells (Lineage-cKit+Sca1+, LKS cells) were FACS-sorted from wildtype murine BM and cultured for 48 hours with low-dose SCF and Flt-3L, which constitute basal conditions known to maintain a certain degree of self-renewal divisions (20, 22), then analyzed by flow cytometry to measure hematopoietic expansion based on absolute live (DAPI-AnnexinV-) CD45+ cell numbers (Fig. 2A).

**Figure 2.**
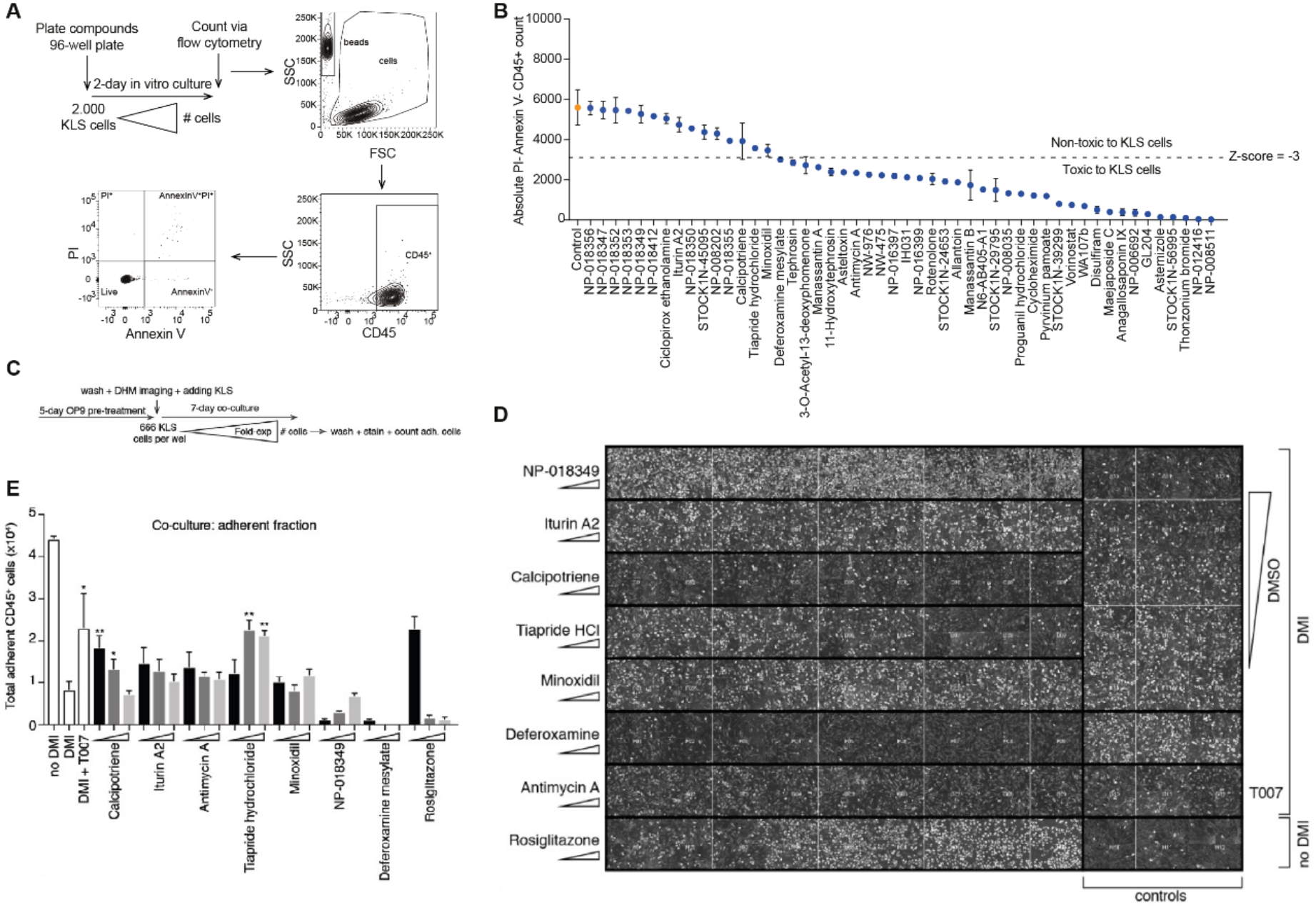
**A.** Schematic representation of the LSK hematopoietic toxicity assay. Compounds were plated with sorted LSK hematopoietic stem and progenitor cells at 1 log higher than the EC_50_ at which they inhibit OP9 adipocytic differentiation. **B.** Absolute count of live CD45+ cells after 2-day culture with the inhibitors of OP9 adipocytic differentiation (Two independent experiments, n=6 replicates). **C.** Schematic representation of the co-culture assay, assessing the expansion of adherent CD45+ cells. OP9 cells were plated at 20.000 cells per cm^2^ in 96-well plates (6.666 cells per well) and treated in triplicates with the retained compound hits at three concentrations: from the EC_50_ of inhibition of OP9 adipocyte differentiation (for Rosiglitazone: EC_50_ of induction), half Log higher and one Log higher. **D.** Representative DHM images of compound-treated OP9 cell monolayers at the time of LSK cell plating. **E.** Total adherent CD45+ cell count after co-culture for each individual compound tested (two independent experiments, combined). LSK, Lineage-Sca1+c-kit+; DHM, Digital Holographic Microscopy.

To impose stringency on the assay, hits were tested for hematopoietic toxicity at a concentration 10-fold higher than the EC_50_ for which they inhibited OP9 adipocyte differentiation. The Z-score was calculated based on average live CD45+ cell (PI-/Annexin V-/CD45+ cells) number of the control group. Compounds exhibiting a Z-score below -3 were classified as toxic to LSK cells and excluded from further consideration (Fig. 2B), leaving 15 compounds for subsequent analyses.

Finally, we tested the effect of the retained hits on colony-forming unit (CFU) potential from total BM mononuclear cells (MNCs), as a functional readout of conserved short-term HSPC potency (23) (Supplemental Fig. 2A). Compounds passed the stringency test if the number of colonies was not further than -3 SD from the mean of the colonies in the control group (DMSO 0-0.3%) (Supplementary Fig. 2B). Additionally, we found that solvent DMSO alone had a marked effect of CFU potential above a concentration threshold (Supplementary Fig. 2C).

### Preventing adipocytic differentiation allows for preservation of hematopoietic support of DMI-treated OP9 cells

We next focused on the commercially available compounds among the remaining candidates, resulting in a set of eight compounds. To determine whether inhibition of adipocytic differentiation preserved the hematopoietic support capacity of OP9 cells, confluent cultures were treated with DMI and the indicated compounds for 5 days, as in Figure 1A. The OP9 monolayers were then carefully but extensively washed, and LSK hematopoietic stem and progenitor cells were seeded onto the OP9 monolayers. Seven days later, hematopoietic support was quantified as the number of adherent CD45+ cells recovered from the co-culture system (Fig. 2C). Undifferentiated OP9 cells supported robust expansion of CD45+ cells, whereas DMI treatment and the associated stromal lipidation markedly impaired this function, as previously described (11). Notably, T0070907, calcipotriol, and tiapride hydrochloride each partially rescued the hematopoietic support capacity of DMI-treated OP9 cells (Fig. 2 D, E).

### Calcipotriol reduces adipocytic infiltration in the BM during irradiation-induced aplasia

Early recovery following myelosuppressive injury depends on the rapid expansion of HSPCs(24). Our results demonstrated that reducing stromal lipid accumulation through exposure to the hits identified in the phenotypic screen enhances support of murine HSPC proliferation *in vitro*. Irradiation is known to induce pronounced adipocytic remodeling of the bone marrow (25), and previous studies have shown that genetic or pharmacological inhibition of lipid accumulation in BM adipocytes promotes hematopoietic recovery following irradiation (14).

Based on these observations, we hypothesized that *in vivo* administration of calcipotriol -also known as calcipotriene-, one of the strongest hits identified in our screen, would remodel the bone marrow adipocytic compartment and thereby improve HSPC function during hematopoietic regeneration following irradiation and bone marrow transplantation. To test this hypothesis, mice received daily calcipotriol injections from the day of irradiation until day 15 after transplantation, and hematopoietic recovery was assessed on day 18 post-transplantation. This time point corresponds to the onset of the exponential recovery phase following transplantation at the limiting BM cell rescue dose used in this study (26) (Fig. 3A).

**Figure 3.**
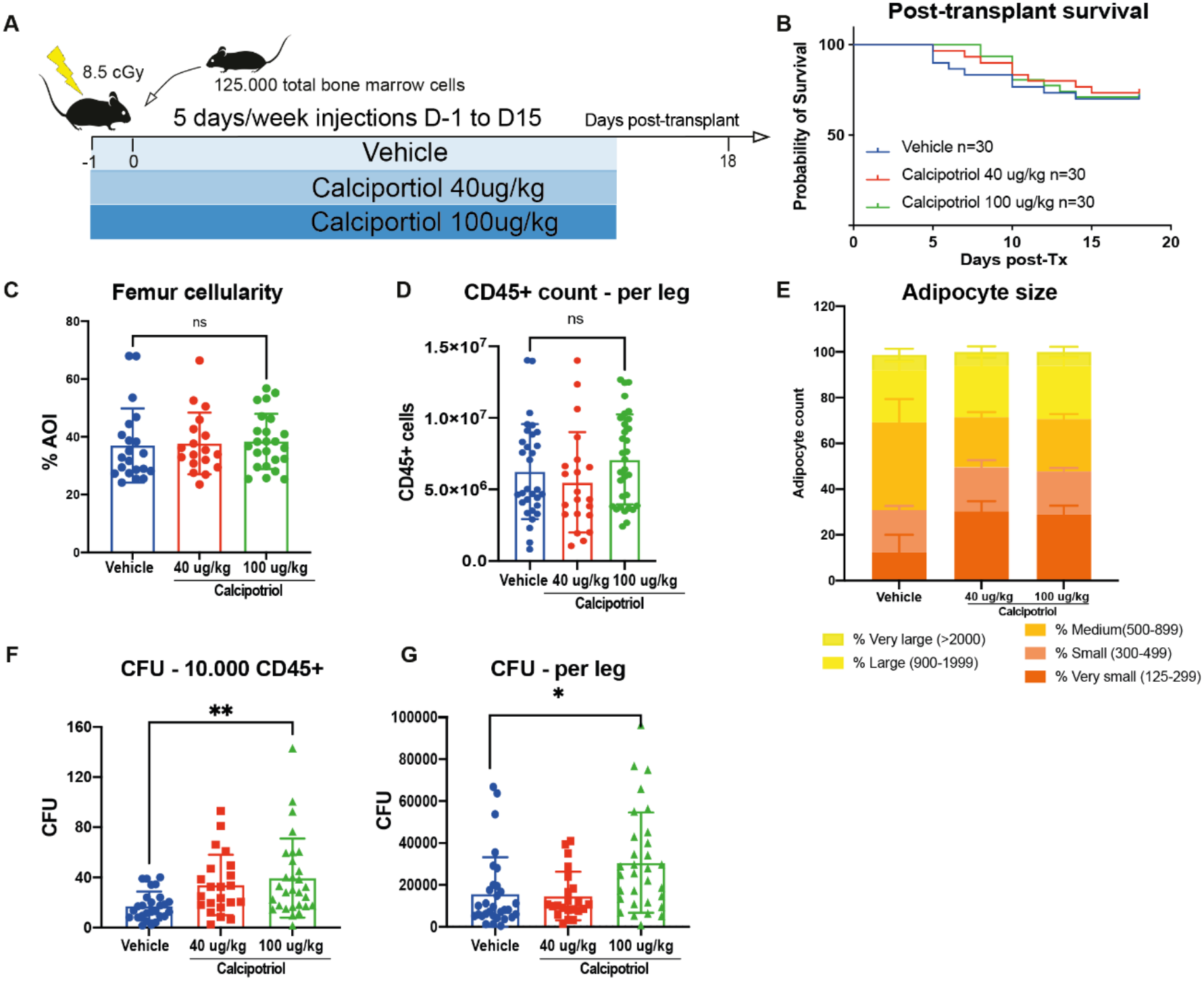
**A.** 8- to 12-week-old female C57Bl/6J mice were lethally irradiated and transplanted with 125,000 total BM cells from CD45.1 donor mice. Mice were injected 5 days a week for 16 days with calcipotriol or vehicle (10% EtOH in PBS). (three independent experiments, n=30 mice per group, combined). **B.** Post-transplant survival. **C.** CD45+ cells from the BM of mice on day 18 post-transplantation. **D.** Histology analysis of femurs at day 18 post-transplantation and quantification of hematopoietic cellularity AOI with MarrowQuant (11). **E.** Histology analysis of tibias at day 18 post-transplantation. Adipocyte size was quantified using StarDist for Adipocytes within the MarrowQuant workflow, and labelled adipocytes classified by size category as indicated in the panel legend (μm2). **F.** CFU assay for total BM of mice on day 18 post-transplantation, 10,000 CD45+ cells per leg were plated in each assay. **G.** CFU assay of the BM of mice on day 18 post-transplantation corrected for the content of CD45+ cells in one leg. Two-tailed Student’s t-test (B, D) was used for statistical analysis. P values * p-value<0.05; ** p-value<0.01. BM, bone marrow; EtOH, ethanol; AOI, area of interest; CFU, colony forming units.

Calcipotriol treatment had no detectable effect on survival or long-term hematopoietic reconstitution following transplantation (Fig. 3B). Bone marrow cellularity was comparable between treatment groups (Fig. 3C, D). However, mice receiving 100 μg/kg/day calcipotriol exhibited reduced adipocyte size and increased colony-forming activity, both when normalized to 10,000 CD45+ cells and when expressed as total CFU output per leg (Fig. 3F, G). These findings indicate that calcipotriol exposure remodels the bone marrow adipocytic compartment and is associated with enhanced short-term hematopoietic progenitor function during recovery from irradiation-induced aplasia.

### Calcipotriol treatment leads to increased support of short-term HSPCs

We next investigated whether bone marrow from calcipotriol-treated primary recipients possessed enhanced hematopoietic reconstitution potential upon secondary transplantation. To this end, bone marrow cells from primary recipients were competitively transplanted into lethally irradiated secondary recipients, and donor chimerism was monitored longitudinally (Fig. 4A). Consistent with an effect on early hematopoietic progenitors, calcipotriol-treated primary recipients exhibited an increased frequency of LKS cells in the bone marrow (Fig. 4B).

**Figure 4.**
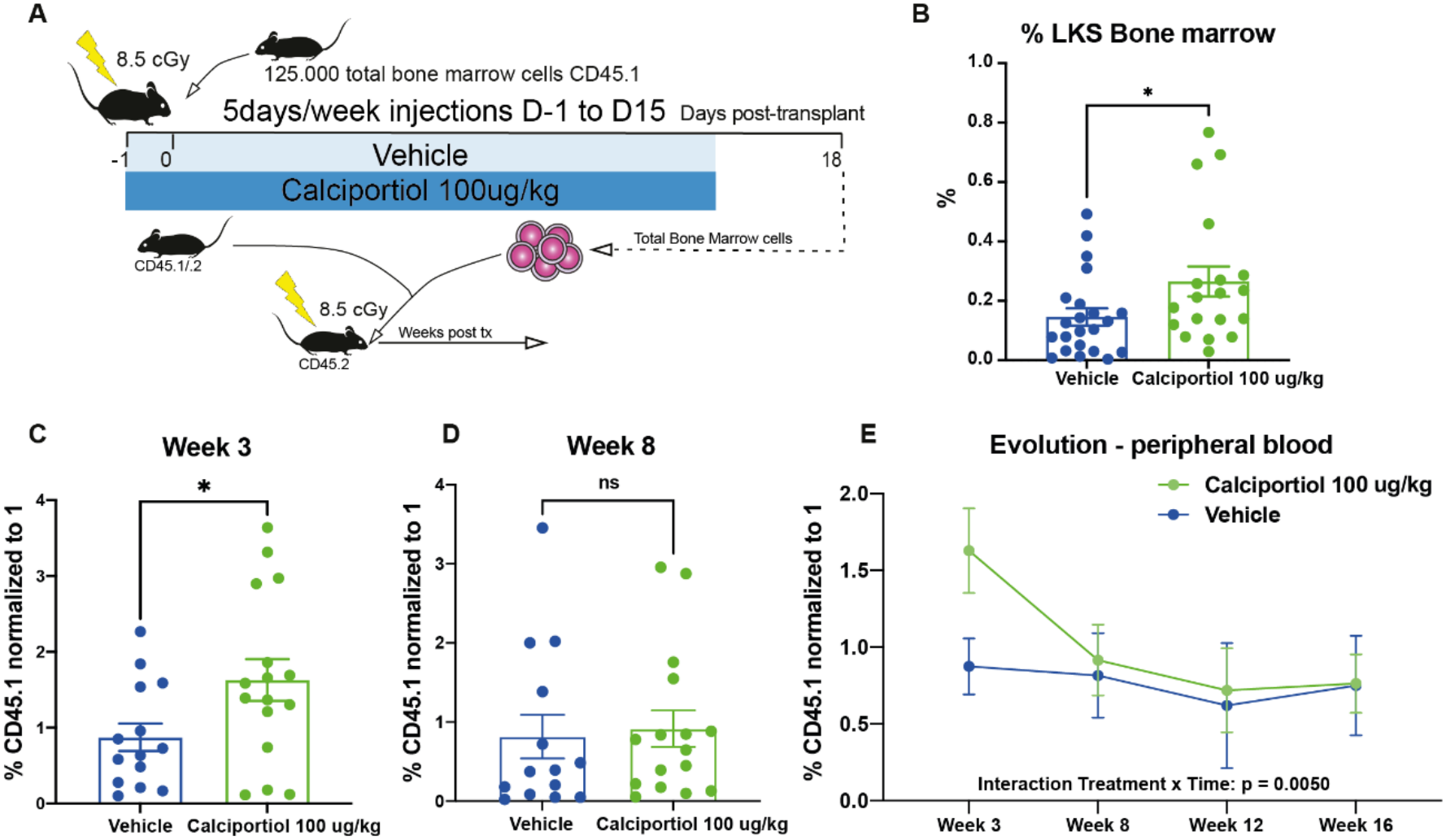
**A.** 8- to 12-week-old female C57Bl/6J mice were lethally irradiated and transplanted with 125’000 total BM cells from CD45.1 donor mice. Mice were injected 5 days a week for 16 days with calcipotriol or vehicle (10%EtOH in PBS). 18 days post transplantation, BM cells were collected and transplanted in competition with CD45.1/.2 total bone marrow cells into lethally irradiated 8-to 12-week old female C57Bl/6J. **B.** Percentage of LKS cells over total CD45.1 bone marrow cells evaluated by flow cytometry at day 18 post transplantation (three independent experiments, n= 20 mice per group, data pooled) **C-E**. Percentage of CD45.1+ cells in circulating blood of recipient mice, normalized to engraftment of the control mice (two independent experiments, n=14 mice for control and n=16 mice for calcipotriol, pooled and normalized) Data are represented as mean ±SEM. Analysis was performed using the unpaired t-test for B-D and two-way ANOVA for E. * p-value<0.05; ** p-value<0.01; *** p-value<0.001.

Analysis of donor chimerism revealed enhanced engraftment at 3 weeks post-transplantation in recipients receiving bone marrow from calcipotriol-treated mice (Fig. 4C). However, this difference was no longer detectable at later time points, including 8 weeks post-transplantation (Fig. 4D, E). Together with the increased CFU activity observed in primary recipients, these findings indicate that calcipotriol treatment enhances short-term myeloid hematopoietic progenitor function without affecting long-term repopulating capacity.

These observations are consistent with the notion that mature, lipidated bone marrow adipocytes support LT-HSPC maintenance and quiescence while constraining the expansion of short-term hematopoietic progenitors.

## Discussion

Our high-throughput screening strategy exploited alterations in cellular refractive indices associated with lipid accumulation during adipocytic differentiation(15). Using this approach, we screened 4,543 compounds and identified 50 candidate molecules capable of modulating lipid accumulation in OP9 cells, a bone marrow stromal cell line committed to the adipocytic lineage, without compromising cell viability. Among these, calcipotriol, a vitamin D analogue, emerged as one of the most promising candidates and was selected for further investigation. Consistent with the established role of vitamin D signaling in promoting osteogenic differentiation of stromal cells (27), calcipotriol inhibited adipocytic differentiation of OP9 cells *in vitro*.

*In vivo*, calcipotriol treatment reduced the number of larger adipocytes within the bone marrow and increased the proportion of smaller, remodeled adipocytes while increasing HSPC frequency and engraftment capacity following irradiation and bone marrow transplantation. These findings further support the concept that the bone marrow microenvironment can be therapeutically targeted to enhance hematopoietic recovery. Notably, vitamin D administration has previously been shown to reduce marrow adiposity and accelerate body weight and white blood cell recovery following irradiation in BALB/c mice(28). The identification of calcipotriol through an unbiased screening approach therefore reinforces both the biological relevance of our assay and the translational potential of targeting adipocytic remodeling during hematopoietic regeneration.

Our findings support a model in which preservation of hematopoietic-supportive bone marrow stromal cells, through the prevention of adipocytic differentiation and lipid accumulation, promotes HSPC expansion during acute hematopoietic recovery. A growing body of evidence highlights the importance of the adipocytic compartment within the bone marrow niche (14, 25, 28–30). Inhibition of adipocyte delipidation delays hematopoietic recovery following irradiation (25), whereas genetic or pharmacological blockade of adipocyte maturation and lipid accumulation accelerates hematopoietic proliferation after transplantation or cytarabine-based chemotherapy in mice (14).Together, these studies, combined with our present findings, highlight the therapeutic potential of targeting the bone marrow adipogenesis differentiation axis to improve hematopoietic recovery.

From a pharmacological perspective, calcipotriol may offer several advantages over previously described approaches. Calcipotriol is already approved for clinical use in topical formulations for psoriasis treatment (31), facilitating future translational development. In addition, it exerts a reduced impact on calcium homeostasis compared with vitamin D due to its lower calcemic activity (32), while retaining potent biological effects. We further found that calcipotriol exhibits favorable solubility in water at relevant concentrations, in contrast to the PPARγ antagonist BADGE(33), which has previously been used to inhibit adipogenic differentiation in similar experimental settings (14).

Despite advances in supportive care, hematopoietic recovery following myeloablative therapy or hematopoietic stem cell transplantation remains a major clinical challenge (34). Mortality following allogeneic transplantation remains substantial, with a large proportion of deaths occurring during the early post-transplant period and resulting from infection-related complications associated with prolonged immune deficiency (35). Accelerating hematopoietic reconstitution and reducing the toxicity associated with conditioning regimens therefore remain important unmet clinical needs (36).

Current therapeutic strategies primarily target hematopoietic stem and progenitor cells directly, whereas the bone marrow niche remains comparatively underexplored as a therapeutic target. Our study provides both a platform for niche-directed drug discovery and a framework for investigating the contribution of adipogenic remodeling to hematopoietic regeneration. Further studies will be required to elucidate the molecular pathways through which the identified compounds modulate stromal cell differentiation and hematopoietic support. Such investigations may not only reveal novel mechanisms governing bone marrow niche function but also provide broader insights into adipocyte biology and tissue regeneration.

## Materials and methods

### OP9 cell culture and adipocytic differentiation

OP9 cells (kindly provided by T. Nakano, Kyoto University, Japan and authenticated by ATCC in June 2021 during the experimental campaign) were maintained in Minimum Essential Media alpha (MEMa) with GlutaMaxTM (Gibco, 32561), 10 % FBS (Gibco, 10101) and Penicillin/Streptomycin (Gibco, 15140) at 37 °C, 5 % CO2. The cells were passaged upon reaching 70-90% confluency. For every experiment the cells were plated at confluence, i.e., 20,000 cells per cm^2^. Microscopy experiments were performed in 384-well plates, for which we plated 2,000 OP9 cells per well in a volume of 30 µl using an automatic liquid dispenser. Tested compounds were plated before the cells using the ECHO500 acoustic dispenser (Labcyte, USA). Adipocytic differentiation was performed for 6 days using a differentiation cocktail containing Dexamethasone (Sigma, D4902, 10 µM), Insulin (Sigma, I0516, 5 μg/ml) and Isobutyl-methylxanthine (IBMX, I5879, 0.5 mM). The differentiation cocktail was added at double concentration in 30 µl of medium immediately after the cells were plated, making a final volume of 60 µl per well.

### Microscopy

Digital holographic imaging was performed in black wall 384-well or 96-well imaging plates (Corning, 353962) using Transmission DHM® T1000 (Lyncée Tec, Switzerland). Plates were pre-coated with Poly-ornithine (Sigma, P3655, 100 mg/L) to prevent cell detachment. The cells were imaged live and without prior liquid manipulation using both a 10x/0.3 NA and 20x/0.4 NA microscope objectives. The best-focus phase images were reconstructed automatically in MATLAB (MathWorks, USA) from the acquired holograms, and the average quantitative phase signal or optical path difference (OPD) was automatically measured using a fixed threshold value.

### Image processing

For analyses of the digital holographic images the cells were first automatically segmented using a fixed threshold at a value slightly higher than the background to remove the contribution of noisy pixels. The average optical path difference (OPD) is then measured within the segmented cells. Subsequently, the value of the four images taken per well was averaged and used as the quantified value for adipocytic differentiation. To count cell numbers or to quantify dead cells with DHM images, a segmentation tool for CellProfiler software(37) was used (Ridler Calvard’s algorithm). Cells were categorized to either ‘undifferentiated’, ‘adipocytic’, ‘dead’ or ‘errors’ within the machine learning-based CellProfiler Classifier. The cells were subsequently counted automatically, using either the Random Forest or k-Neighbors classification algorithms, with cells at the borders of the images excluded from the analysis.

### *In vitro* HSPC hemato-toxicity/proliferation assay

2,000 LKS cells were extracted from 8-12-week-old female C57Bl/6J mice and cultured in low adherence round bottom 96-well plates (ThermoScientific) in serum-free Stemline II Hematopoietic Stem Cell Expansion medium (S0192, Sigma) containing 1 % Pen/Strep (Gibco), 100 ng/mL SCF (RnD) 2 ng/mL Flt3-L (RnD) and 20 ng/mL Il-3 (RnD). After a two-day culture, the cells were stained on ice with a mix containing anti-CD45-APCCy7 antibody (1:200), AnnexinV-488 (1:250), PI and 2 µl CountBright beads directly added into the media. After 30 min staining and without any further manipulation to ensure less variability between samples, the plates were analyzed using the High Throughput Sampler (HTS) module of a LSRII (Becton Dickinson, USA) flow cytometer. For accurate cell counting, the HTS module was programmed to mix the wells thoroughly before sample uptake.

### HSPC and OP9 cell co-culture

OP9 cells were plated at 20,000 cells per cm^2^ in 96-well plates (6,666 cells per well) and treated with the compounds at three concentrations: from the EC_50_ of inhibition of OP9 adipocyte differentiation (for Rosiglitazone: EC_50_ of induction), half Log higher and one Log higher. After 5 days and without any further manipulation, the cells were imaged by DHM after washing the media to replace it with pre-warmed IMDM 10 % FBS and 1% Pen/Strep. The washing was done using the Caliper Sciclone ALH 3000 (Caliper Life Sciences, USA) and consisted of 4 cycles of removing 140 µl media and adding 140 µl fresh IMDM media, to ensure dilution of the previous media and the compounds by > 100-fold without distzrbing the monolayer. The wells were left with 100 µl IMDM 10 % FCS and 1 % Pen/Strep. The OPD value of each well was recorded again to correlate the extent of adipogenesis with hematopoietic proliferation post-co-culture. LKS cells were extracted from B6 ACTb-EGFP mice and plated at a ratio of 1:10 initial OP9 cells (666 LKS cells per well) in volume of 100 µl IMDM 10 % FBS and 1% Pen/Strep, totalling 200 µl volume per well. After 7 days co-culture, the 96-well plates were removed from the incubator and laid on ice. To count non-adherent cells, the cells were stained with CD45-PacBlue at final concentration of 1:200, PI at 1:1,000 and 5 µl CountBright beads (C36950, Invitrogen) directly added to the media. Without any further manipulation, the plates were analyzed using the HTS module of a LSRII (Becton Dickinson, USA) flow cytometer. The settings were programmed to mix the wells thoroughly before sample uptake. To count adherent cells, separate plates were taken from the incubator, the media manually removed, and wells washed once with 200 µl PBS. 40 µl of Trypsin EDTA (0.5 %, 25300-054, Gibco) was added to each well and incubated for 5 min at 37 °C. 160 µL of ice-cold PBS containing FCS (to neutralize the trypsin), CD45-APCCy7 (1:200), PI (1:1,000) and CountBright beads were added to the plates. The plates were stained on ice and directly analysed via flow cytometry with the same settings as for the non-adherent cells.

### Fluorescence-activated cell sorting (FACS)

For HSPC sorting prior to co-culture with OP9 stroma, BM was crushed as above and the filtered BM pellet was resuspended in 5 mL RBC lysis buffer (420301, Biolegend) for 1 min at RT. The buffer was washed with PBS 1mM EDTA and the pellet stained on ice for 15 min with 50 µl biotinylated ‘lineage’ antibodies (558451, BD), per 6 bones (or 1 mouse) in PBS, 1 mM EDTA. The sample was washed and stained on ice for 10 min with 50 uL magnetic beads of the same kit in PBS, 1 mM EDTA. The samples were washed and filtered prior to lineage depletion using the AutoMACS Pro (Miltenyi Biotec, USA). After depletion the negative fraction was resuspended in an antibody mix containing antibodies against Streptavidin-TxRed (1:200), cKit-PECy7 (1:200), Sca1-APC (1:100) and PI (1:1000). Cell sorting was performed on a FACSAria II or a FACSAria Fusion (Becton Dickinson, USA) cell sorter.

### *In vivo* transplantation assay

Mice were housed in 12h day-night light cycles and provided with sterile food and water. Experiments were carried out in accordance with the Swiss law and with approval of the cantonal authorities (Service Veterinaire de l’Etat de Vaud). 8- to 12-week-old C57BL/6J female mice (unless otherwise specified) underwent lethal x-ray irradiation (8.5 cGy, split in two doses 4 h apart using RS-2000, RAD SOURCE) followed the next day by the transplantation of 125’000 total BM cells post red blood cell lysis (420301, Biolegend), from MHC-compatible C57BL/6J Ly5.1 mice (CD45.1) in volume of 200 µl PBS 1mM EDTA via tail intravenous injection. Total BM cells were extracted from femur, tibia and pelvis of MHC-compatible donors, by crushing. A dose of CD45.1 125’000 total BM cells was experimentally identified as the limiting number of cells needed for engraftment after lethal irradiation in our animal facility(26) (REF). The mice were given antibiotics Baytril (30 mg Enrofloxacin, Bayer) and AmoxyMepha (5 mg Amoxicillin, Mepha Pharma AG) as well as paracetamol (500 mg, Dafalgan) in 250 ml sterile water for the first two weeks after the transplantation (changed once per week). IP injections with the freshly prepared compounds started on the day of irradiation and were carried out 5 days a week for 15 days. Control mice were injected with the relevant vehicle.

For secondary transplants, 8- to 12-week old C57BL/6J female mice underwent lethal x-ray irradiation followed the next day by the transplantation of total BM cells from the primary mice, post red blood cell lysis (420301, Biolegend in a volume of 300 µl PBS 1mM EDTA via tail intravenous injection. For competitive transplant of mice treated with calciportiol, C57BL/6J mice received a mix of total BM from treated mice and double congenic competitor (CD45.1+CD45.2+ mice) at a 1:1 (0.5M) ratio or 1:7.5 (200k against 1.5M).

### CFU assay

The BM fraction of post-transplant mice was isolated from murine femur, tibia and pelvis. For the CFU assays, the pellets were resuspended in 1mL ice-cold PBS, 1 mM EDTA and 10 µl of the resuspension added to an antibody mix containing antibodies against CD45-APCeFluor 780 at a final concentration of 1:200, Ter119-Alexa Fluor 700 at 1:200 and 10 µl CountBright beads (C36950, Invitrogen). After 30 min staining on ice and no washing step, the volume was raised with PBS EDTA containing DAPI at 1 ng/mL and 2 % FBS. The samples were then run on the LSRII (Becton Dickinson, USA) flow cytometer and hematopoietic cells were counted based on FSC/SSC singlets and DAPI-/CD45+ to determine the volume of unstained cells for subsequent plating into methylcellulose.

The CFU assay was performed according to the manufacturer’s instructions of the STEMvision automated CFU counter (STEMCELL Technologies, USA). For the analysis of the regenerative function of murine HSPCs, the equivalent of 10.000 DAPI-/CD45+ cells were added to the methycellulose (Methocult GF M3434, STEMCELL Technologies) and plated at 1.1 mL per well in a SmartDish 6-well plate (STEMCELL Technologies, USA) in duplicates. For the analysis of the regenerative function of total BM cells treated with the screening compounds, the methylcellulose aliquots were prepared with the compounds on the previous day and kept at 4 °C. The concentrations of the compounds were adapted to the volume of methylcellulose, as well as the corresponding DMSO controls. 10.000 MNCs from the BM of crushed, filtered and RBC-lysed pellets were then plated into methylcellulose (STEMCELL Technologies, USA). Finally, and after 8 days of culture, the wells were imaged using the STEMvision automated CFU counter (STEMCELL Technologies, USA). Total colony numbers were automatically counted.

### Antibodies

The ‘lineage’ antibody cocktail from BD contains a mixture of biotinylated antibodies against CD3, CD11b, CD45R/B220, Ly-6G, Ly-6C and TER-119 (51-9000794, BD Biosciences). For FACS, additional antibodies used were: Streptavidin-TxRed (S872, Invitrogen), cKit-PECy7 (105814, Biolegend), Sca1-APC (108112, Biolegend), CD45-APCeFluor 780 (47-0451-82, Invitrogen), CD45-APC/Cy7 (103116, Biolegend) Ter119-Alexa Fluor 700 (116220, Biolegend). To assess reconstitution post transplantation, antibodies were: CD45.1 FITC (A20, BioLegend 110706), CD45.2 Pacific blue (104, BioLegend 109820), CD3 PE (17A2, BioLegend 100206), CD19 PE (6D5, BioLegend 115507), Gr1 APC (RB6-8C5, BioLegend 108412), F4/80 APC (BM8, BioLegend 123116).

For BM analysis, antibodies were biotinylated antibodies against CD3, CD11b, CD45R/B220, Ly-6G, Ly-6C and TER-119 (51-9000794, BD Biosciences), Streptavidin Pacific orange (S32365, Invitrogen), cKit PE-Cy7 (2B8, BioLegend 105814), Sca1 BV711 (D7, BioLegend 108131), CD45.2 AF700 (104, BioLegend 109822), CD45.1 FITC (A20, BioLegend 110706). Data were recorded using BD LSR-Fortessa (Becton Dickinson) or Gallios (Beckman Coulter) and analyzed using FlowJo (Tree Star).

### Histology

For the histological assessment of BM adiposity and hematopoietic content, the extracted femurs and tibias were fixed in 10 % formalin for 24h at 4 °C and washed 3 times for 15 min in PBS at RT. The bones were then decalcified overnight in a Tri-Na citrate and formic acid solution at RT or in EDTA 0.4M pH 7.2 for 3 weeks, and then thoroughly washed under running tap water. The bones were placed in 70 % ethanol at 4 °C before paraffin inclusion. The bones were then cut longitudinally in 3-4 µm sections and stained with Hematoxylin and Eosin. Semi-automated quantification of the red (hematopoietic) and yellow (adipocytic) BM was performed using the MarrowQuant analysis tool after imaging on an automated slide scanner (Olympus VS120-SL) at 20x (11). All slides were imaged on an automated slide scanner (Olympus VS120-SL) at 20x.

### Statistics

p-values were calculated using unpaired two-tailed Student’s t-test or one-way ANOVA with GraphPad Prism 9. Statistical difference analyses of Kaplan-Meier survival curves were performed using Log-rank (Mantel-Cox) test. Experiments were pooled and statistics were done on the pooled data. All individual experiments where significant differences were found on the pooled data showed trends in the same direction. To highlight statistical significances in Fig.s, the following annotations for p values: *, p-value<0.05; **, p-value<0.01; ***, p-value<0.001; ****, p-value<0.0001 were used.

### Authors contribution

ON and VC initiated the project. FS, VC and ON conceived the ideas and analyzed the results with the help of AAC. VC, FS, AAC and ON wrote the manuscript with the help of BW. VC and AO performed all the *in vitro* screening experiments. FS performed most *in vivo* validation experiments with the help of VC, AO, SFL and AAC. RS helped with the image quantification and the immunostainings. DB, FK and GT helped design and perform the initial screen. TS contributed to writing and editing the manuscript. During the preparation of this work, the authors used Microsoft copilot for English editing and improved readability. The authors reviewed and edited the output as needed and take full responsibility for the content of the published article.

## Acknowledgement

This project would not have been possible without the support of the EPFL animal facility (CPG) and the animal caretakers, the EPFL and UNIL flow facilities, in particular Danny Labes, the EPFL histology facility and the EPFL Biomolecular Screening Facility.

## Funding

FS is funded by the SNSF MD-PhD grant 183986. ON is funded by the SNSF Professorship grant PP00P3_144857, 183725 and 320030-231787.

## Supplementary Materials

**Supplemental Figure 1.**
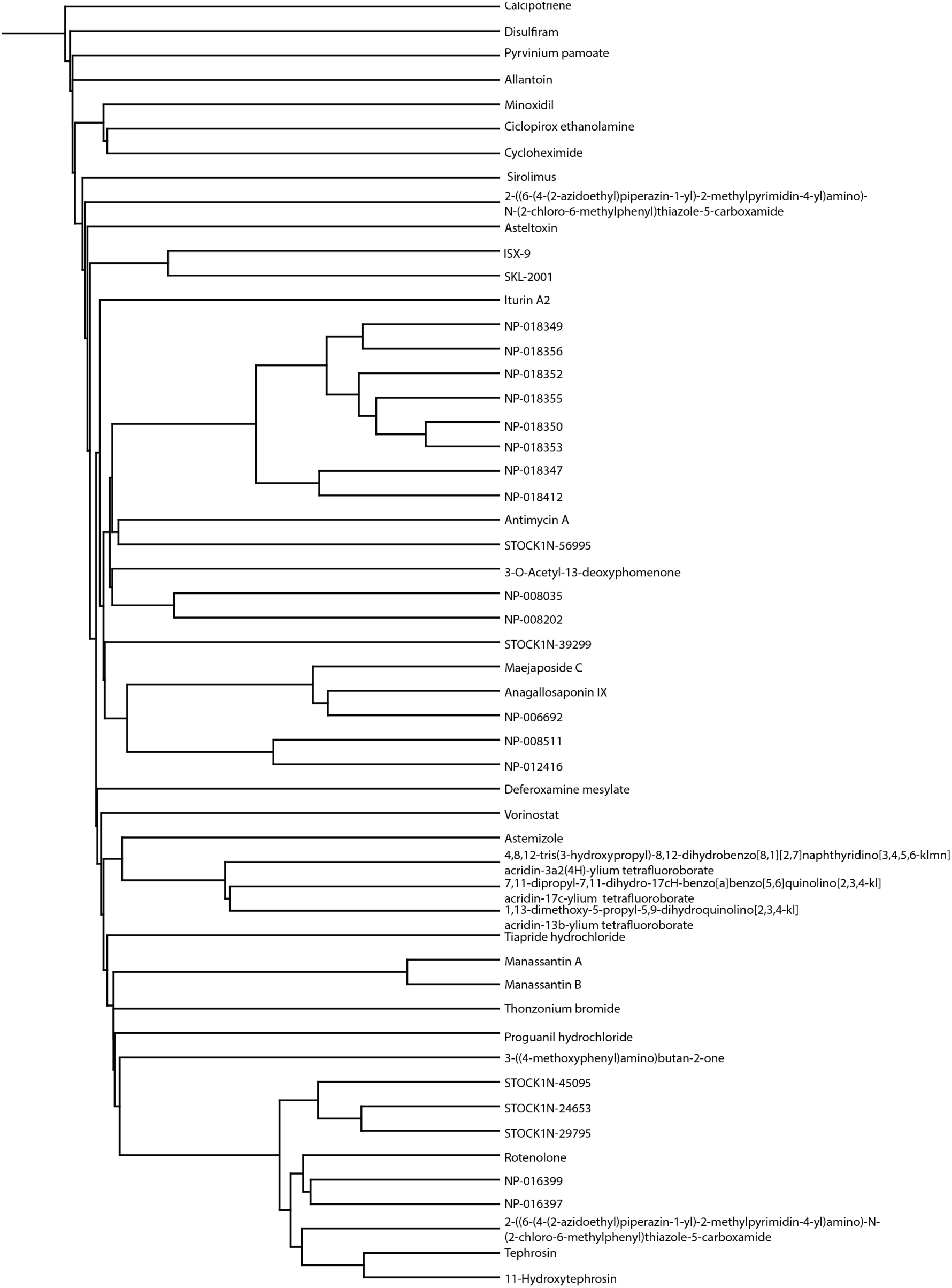
Chemical similarities of identified inhibitors. Agglomerative, single-linkage clustering dendrogram that uses Tanimoto indexes (also known as Jaccard Indexes) between extended connectivity fingerprints of the structures to calculate their similarity of the compounds identified. The distance between two clusters is the distance between the most similar structures of the clusters.

**Supplemental Figure 2.**
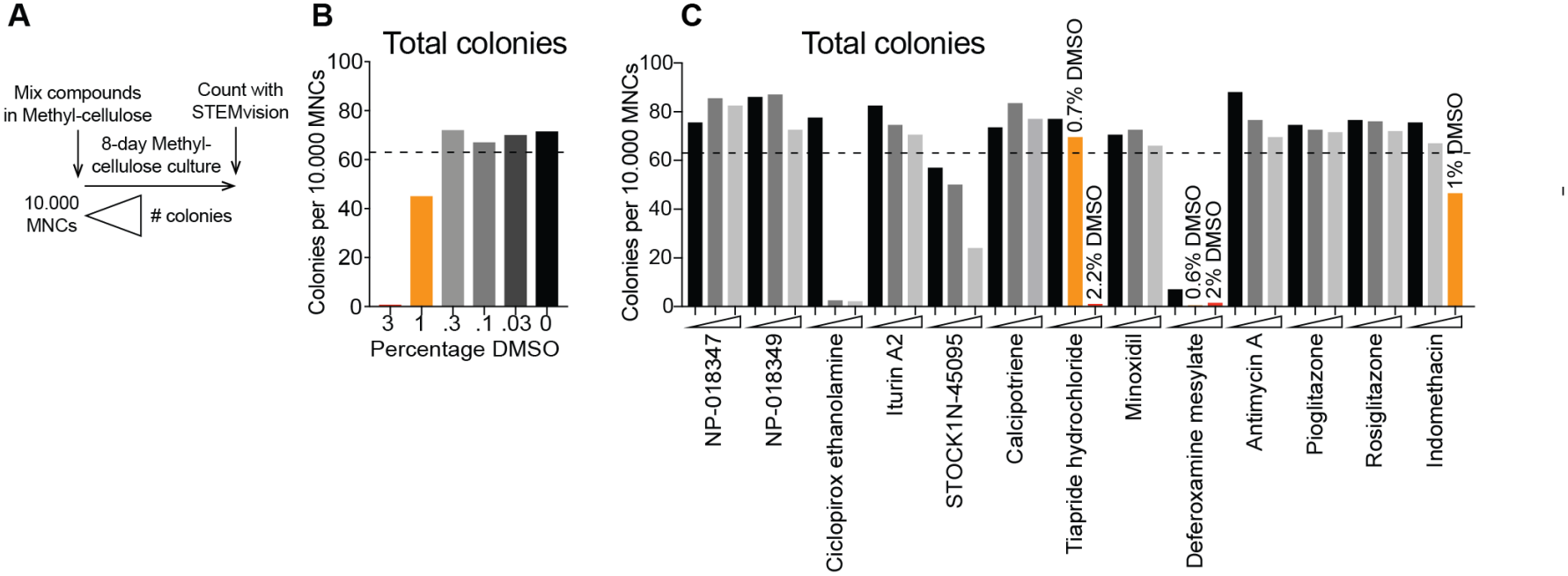
**A.** Schematic representation of the colony forming unit (CFU) assay. Methylcellulose aliquots were prepared with the compounds on the previous day and kept at 4 °C. The concentrations used ranged from the EC50, at which they inhibit OP9 adipocytic differentiation, to half-log higher and 1 log higher. 10.000 MNCs from the bone marrow of crushed, filtered and RBC-lysed pellets were then plated into methylcellulose. After 8 days of culture, the wells were imaged using the STEMvision automated CFU counter. **B-C.** Total colony numbers were automatically counted. Dashed line represents cutoff at average minus three times the standard deviation of the DMSO controls (0 – 0.3%). Yellow and red bars represent cases in which the toxic effect of the compound cannot be distinguished from the DMSO concentration used.

## Notes

### Competing Interest Statement

The authors have declared no competing interest.

